# Aperiodic cortical responses associated with auditory-evoked K-complexes predict subjective experience during NREM sleep

**DOI:** 10.64898/2026.12.22.776132

**Authors:** Leila Salvesen, Davide Marzoli, Adriana Michalak, Damiana Bergamo, Francesco Pietrogiacomi, Isabella De Cuntis, Bianca Pedreschi, Valentina Elce, Martin Dresler, Yevgenia Rosenblum, Giulio Bernardi

## Abstract

Sensory stimuli delivered during NREM sleep can trigger complex cortical responses including prominent slow waves known as evoked K-complexes. These responses may reflect the ongoing state of the sleeping brain while also constituting substantial perturbations of cortical activity. However, how these evoked responses and their associated neural dynamics relate to subjective experience during sleep remains unknown. Here, we combined sensory stimulation, high-density EEG, and a serial-awakening paradigm across 100 overnight recordings from 25 healthy adults to investigate how auditory-evoked slow waves and associated changes in aperiodic brain activity relate to subjective experience during N2 sleep. Auditory-evoked slow waves were accompanied by changes in aperiodic activity that varied substantially across trials, with the most consistent effect including a steepening of the high-frequency slope. Compared with awakenings without preceding stimulation, auditory stimulation followed by an evoked slow wave was associated with more perceptual and less thought-like conscious experiences, but not with consistent differences in perceived sleep depth, sleepiness, dream recall, or vividness. Importantly, distinct patterns of aperiodic slope changes were associated with perceived sleep depth and sleepiness, the recallability of conscious content, and the perceptual quality and vividness of experience. Together, these findings demonstrate that the aperiodic cortical responses associated with auditory-evoked slow waves provide information about multiple dimensions of subjective experience during NREM sleep, highlighting the potential of sensory perturbations to probe the neural dynamics underlying sleep consciousness.

**Significance Statement:** Sensory stimulation during NREM sleep can evoke complex, multicomponent cortical responses, including K-complexes, which may both reflect ongoing brain states and induce transient changes in cortical activity. However, how these responses relate to subjective experience remains poorly understood. Here, we show that auditory-evoked K-complexes are accompanied by highly variable changes in aperiodic cortical activity associated with multiple dimensions of subjective experience, including perceived sleep depth, sleepiness, recallability of conscious content, and the perceptual quality and vividness of experiences. These findings indicate that evoked cortical responses provide information about subjective experience beyond the mere occurrence of a K-complex, highlighting the potential of sensory perturbations to probe the neural dynamics associated with consciousness during sleep.

## Introduction

Sensory stimuli delivered during non-rapid-eye-movement (NREM) sleep can trigger complex, multicomponent cortical responses, including prominent slow waves known as evoked K-complexes (Laurino et al., 2014). The negative deflection of the K-complex reflects a cortical down-state, characterized by a transient reduction in neuronal firing (Cash et al., 2009). This transient suppression forms part of a broader response to stimulation that can also include subsequent increases in higher-frequency activity (Grollero et al., 2025; Laurino et al., 2019). Notably, the latency, amplitude, and spectral characteristics of these responses can vary across stimuli and across presentations of the same stimulus, depending on both stimulus properties and the ongoing brain state (Ameen et al., 2022; Dang-Vu et al., 2011; Grollero et al., 2025; Nicholas et al., 2006). Thus, these responses may reveal properties of the ongoing brain state while also constituting substantial perturbations of cortical activity.

Although the electrophysiology and proposed functions of sensory-evoked K-complexes have been extensively investigated (Colrain, 2005; Halász, 2016), their relationship with the sleeper’s subjective experience remains poorly understood. Studies of spontaneous sleep linked different patterns of low- and high-frequency cortical activity to distinct dimensions of subjective experience. Reduced posterior slow-wave activity is associated with a greater likelihood of reporting conscious experiences upon awakening, while regional high-frequency activity has been linked to specific dream contents (Siclari et al., 2017). Large frontal slow waves accompanied by high-frequency activation have also been associated with successful recall of dream content (Siclari et al., 2018). Perceived sleep depth is related to the relative expression of high-frequency activity, although this relationship also depends on ongoing conscious experience (Michalak et al., 2026; Stephan et al., 2021). These observations suggest that the spectral activity accompanying an evoked K-complex may be informative about subjective experience even when the presence of the slow wave is shared across trials.

The aperiodic component of the electroencephalogram (EEG) offers a way to characterize these responses across frequencies. Its spectral slope describes the decline in power with increasing frequency after accounting for oscillatory contributions (Donoghue et al., 2020; Wen & Liu, 2016). Computational work has linked this slope to the relative contributions of synaptic excitation and inhibition (Gao et al., 2017). Empirically, high-frequency spectral slope distinguishes wakefulness from sleep and varies over the course of individual slow waves (Lendner et al., 2020). Measuring changes in slope from before to after stimulation provides a compact description of spectral changes across the response interval, encompassing the K-complex itself and its accompanying activity. This offers a complementary perspective on response variability to measures based on the sole slow-wave occurrence.

Here, we combined sensory stimulation, high-density EEG, and serial awakenings across 100 overnight recordings from 25 healthy adults to examine how cortical responses associated with auditory-evoked K-complexes relate to subjective experience during N2 sleep (Figure 1). We focused on auditory stimulation trials containing an evoked K-complex to examine how variability in the associated aperiodic response relates to subjective experience among trials sharing this identifiable electrophysiological component. Awakenings without preceding stimulation served as a reference condition. We quantified pre-to-post-stimulus changes in aperiodic slope and related them to reports obtained following awakenings a few seconds later. We tested whether variation in these responses was associated with perceived sleep depth, sleepiness, the reported presence and recallability of conscious experiences, and their perceptual quality and vividness.

**Figure 1.**
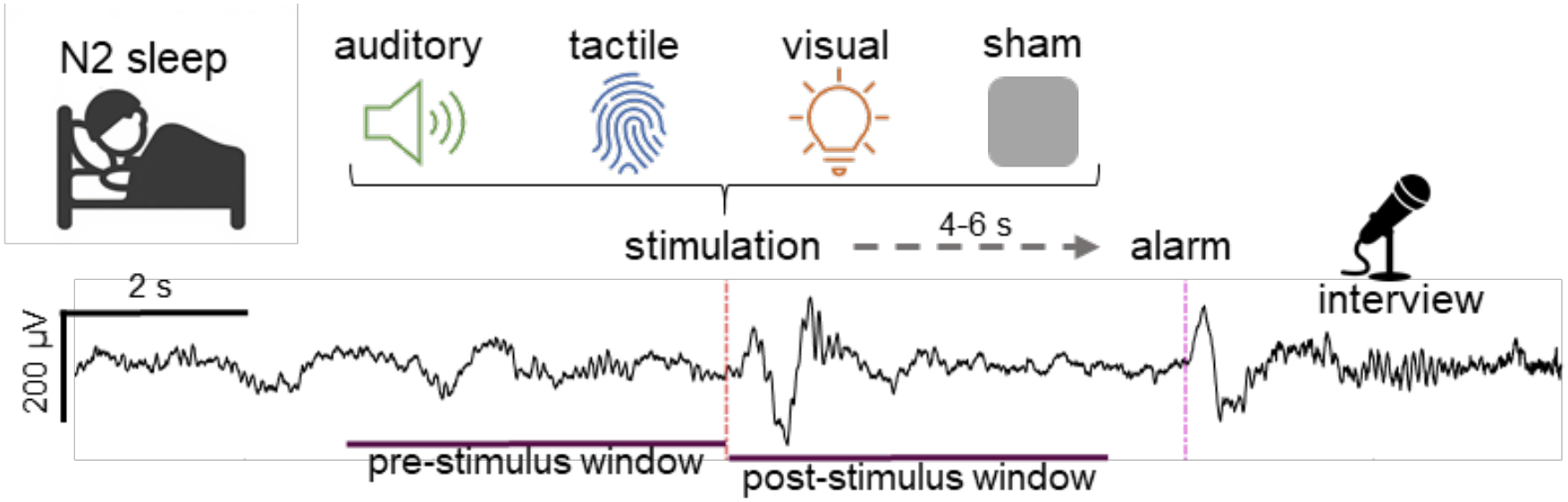
Experimental paradigm. Participants slept overnight while high-density EEG was continuously recorded. During stable N2 sleep, trials consisted of either an auditory, tactile, or visual stimulus, or a sham condition in which no stimulus was delivered. The present work focused on auditory stimulation as this sensory modality more consistently elicited detectable slow waves and produced significantly larger evoked slow waves than visual and vibrotactile stimulation. For each trial, EEG activity was analyzed within pre-stimulus and post-stimulus windows to quantify stimulus-induced changes in the aperiodic spectral slope. Following a delay of 4–6 s after stimulation onset, participants were awakened by an alarm and interviewed regarding the presence and characteristics of any conscious experience immediately preceding awakening, as well as their subjective sleep depth and sleepiness ratings. The schematic EEG trace illustrates the temporal sequence of stimulation, neural response, awakening, and experience sampling.

## Methods

### Participants

Potential volunteers between 18 and 40 years of age were recruited through advertisements and by word of mouth. The following exclusion criteria were applied: irregular bed and rise times; less than 6 hours or more than 9 hours of sleep per night; low subjective sleep quality (Pittsburgh Sleep Quality Index (Buysse et al., 1989), score > 8); extreme chronotype (Morningness-eveningness questionnaire (Horne & Ostberg, 1976), score > 70 or < 30); excessive daytime sleepiness (Epworth Sleepiness Scale (Johns, 1991), score > 14); excessive anxiety (Beck’s Anxiety Inventory (Beck et al., 1988), score > 18) or depressive symptoms (Beck’s Depression Inventory (Beck et al., 1961), score > 14); use of medications known to significantly affect sleep patterns, brain functioning, or behavior; current or past diagnosis of sleep, cognitive, neurological, psychiatric, or neurodegenerative disorders; history of alcohol or drug abuse in the last six months; pregnancy or breastfeeding; the presence of contraindications to MRI examination (e.g., pacemaker, metallic foreign bodies, etc.). The study was approved by the local Joint Ethical Committee for Research of the Scuola Superiore Sant’Anna and the Scuola Normale Superiore (resolution 22/2020). Written informed consent was obtained from all participants. Volunteers received monetary compensation for their participation in the study.

A total of 33 volunteers were screened for participation, of which four were excluded based on inclusion criteria. Among those enrolled, four participants were excluded (three after two nights and one after one night) due to difficulty falling asleep during the experimental sessions. The final sample included 25 participants who completed four overnight experimental sessions (100 nights in total).

### Experimental design

Participants underwent four non-consecutive overnight sleep sessions in the laboratory, combining high-density EEG recording with a sensory stimulation protocol and a serial awakening paradigm to sample conscious experience (Michalak et al., 2026).

During the initial screening interview, the eligible participants received a detailed description of the experiment and the dream questionnaire used to collect information about subjective experiences following each awakening. Volunteers also received an actigraph (MotionWatch 8, CamNtech©) and were asked to wear it on their non-dominant wrist to monitor rest-activity patterns until completion of the fourth and last experimental night. The actigraphic data were checked before each experimental night to ensure that participants had regular bed and rise patterns, and no significant sleep restrictions in the days leading to the experiment.

Participants arrived at the sleep laboratory at approximately 8:30 PM and underwent a standard preparation phase prior to sleep. Throughout each night, brain activity was recorded using high-density EEG (256 electrodes; eego™mylab with waveguard™original caps, AntNeuro) with an online sampling rate of 500 Hz. EEG signals were referenced online to the Z12 electrode, positioned roughly posterior to Cz in accordance with the 10–20 system. Electrode impedance was brought below 20 kΩ, and electrode position was digitized (xensor™, AntNeuro) before the beginning of the experiment. The polysomnographic setup also included: vertical and horizontal electrooculography (EOG), chin electromyography (EMG), electrocardiography (ECG), and a respiratory belt. As detailed below, three stimulation devices were placed on each participant before sleep.

### Sensory stimulation protocol

During the experimental nights, sleep staging was performed online based on the standard criteria outlined in the American Academy of Sleep Medicine (AASM) Scoring Manual v. 2.6 (Berry et al., 2020). Single brief visual, auditory, or vibrotactile stimuli (50 ms duration) were administered during consolidated N2 sleep (Figure 1). Auditory stimuli consisted of 1000-Hz pure tones (5-ms ramp-up and ramp-down) delivered binaurally through stereo in-ear headphones (Maxrock, Guangdong, China) at an intensity of approximately 40 dB. Visual stimuli consisted of red-light flashes delivered through LEDs integrated into a custom-made sleep mask (*FL1P-8QW-2-R12V*, Mallory Sonalert Products Inc., IN, US), whereas vibrotactile stimuli consisted of 80-Hz mechanical vibrations applied to the right index fingertip (*Tactor* and *Tactamp*, Dancer Design, Ingleton, UK).

During stimulation trials, experimenters monitored the EEG for a K-complex following stimulus delivery. When a K-complex was identified online, participants were awakened with a 1.5-s computerized alarm delivered 4–6 s after stimulus onset. Online identification guided the acquisition procedure, whereas trial inclusion was determined using the offline criteria described below.

No-stimulation control trials (sham) used the same auditory stimulation setup and timing, with the sound output muted. The onset of the muted stimulus defined the reference time for EEG analyses, and participants were awakened by the same 1.5-s computerized alarm 4–6 s later. Sham trials were not timed to spontaneous K-complexes, and the presence or absence of these events was not used as a criterion for trial selection.

Stimulations and awakenings were performed at least 15 min after sleep onset and following at least 5 min of stable N2 sleep. Awakenings from other sleep stages were avoided to minimize alterations to sleep structure and sleep-related processes. To reduce potential cross-stage influences and memory carry-over, stimulations and awakenings were also avoided within 10 min of the end of a REM sleep period.

Trial order was guided by a predefined sequence intended to distribute the different sensory modalities and sham trials across the early, middle, and late portions of the night over the four recording sessions. Experimenters adjusted this sequence according to the participant’s responsiveness, while maintaining the aim of sampling different modalities within each night and at different times of night. If stimulation did not elicit a visually identifiable K-complex, the stimulus was repeated once using the same sensory modality after an interval of at least 2 min. If the second attempt also failed, the experimenter switched to a different sensory modality or to a sham trial, after a further interval of at least 2 min. This approach was adopted to mitigate any potential habituation effects.

Experimenters were instructed to perform up to four awakenings per sleep cycle, with a target of 8–12 awakenings per night. Experimental sessions concluded at approximately 7 AM. Only participants who completed all four experimental nights were included in the analyses.

Although the experimental protocol included auditory, visual, and vibrotactile stimulation, the present analyses were restricted to auditory trials. This choice was motivated by the greater efficacy of auditory stimulation in eliciting the evoked slow waves targeted by the experimental paradigm. Auditory stimulation more consistently elicited detectable slow waves and produced significantly larger evoked slow waves than visual and vibrotactile stimulation ((Laurino et al., 2014; Riedner et al., 2011); Supplementary Figure S1) . Restricting the analyses to auditory trials therefore provided a more homogeneous set of trials in which the physiological perturbation of interest was reliably induced, while limiting the number of statistical comparisons.

### Subjective reports upon awakening

Upon each awakening, participants were asked a series of pre-recorded questions regarding their subjective experience. A detailed manual explaining all definitions and questions included in the questionnaire was read by the experimenters to all participants during the screening interview (Michalak et al., 2026). Moreover, volunteers were instructed to practice answering the questionnaire each morning for one week to familiarize themselves with the questions and scales (Siclari et al., 2013). Before the start of each experiment, all questions and their meanings were reviewed with the participants.

During the experiment, a custom-made MATLAB code written with *PsychToolbox-3* (Kleiner et al., 2007) was used to play the questionnaire and record the participants’ responses. First, participants were asked to describe what was going through their minds just before they woke up. According to their responses, reports were classified into one of the following three categories (Wong et al., 2025): ‘*conscious experience*’ (CE), if the report described some kind of contentful subjective experience including thoughts, images, sensations, or emotions; ‘*conscious experience without recall of content*’ (CEWR), if the report indicated the impression of having dreamt but no specific contents were recalled; ‘*no conscious experience*’ (NCE) if the report indicated no subjective content of experience.

For reports classified as CE, participants rated the thought-like versus perceptual character of the experience on a 5-point scale from 1 (*purely thought-like*) to 5 (*purely perceptual*), and its vividness on a 5-point scale from 1 (*not vivid at all*) to 5 (*extremely vivid*). Several other dream dimensions were evaluated as part of the protocol, including bizarreness, awareness of the dreaming state, emotional valence and intensity, and completeness and accuracy of the recall, but were not considered in the present study. Regardless of the presence and type of conscious content report, participants were also asked to rate their sleep depth level immediately before awakening using a 5-point Likert scale from 1 (*feeling fully awake*) to 5 (*feeling deeply asleep*), as well as their subjective sleepiness level upon awakening, using a 5-point Likert scale from 1 (*not sleepy at all*) to 5 (*extremely sleepy*). Participants were also asked whether they had perceived a sensory stimulus immediately before the awakening alarm. These responses were collected as part of the broader protocol and were not included in the present analyses.

### EEG data preprocessing

Recordings were segmented into 362-second-long epochs ending two seconds after the onset of the alarm sound. All segments were assessed offline based on standard scoring criteria to verify that the awakenings occurred during stable N2 sleep before entering the preprocessing procedure (Berry et al., 2020).

Retained data segments were preprocessed using a custom, semi-automated pipeline developed in MATLAB (The MathWorks) and based on the EEGLAB toolbox (version 2021.0). Line noise was removed using the *ZapLine plus* toolbox (de Cheveigné, 2020; Klug & Kloosterman, 2022), while noisy channels were identified and excluded using the *PREP pipeline*’s *findNoisyChannels* wrapper function (Bigdely-Shamlo et al., 2015). Artifacts were reduced via *independent component analysis* (ICA; *runica* function, Delorme & Makeig, 2004). For this, we first created a copy of the raw, unfiltered data (Stropahl et al., 2018). All data epochs recorded during the same night were low-pass filtered at 45 Hz (*pop_eegfiltnew* function), high-pass filtered at 0.5 Hz, and then concatenated. Channels previously identified as bad were excluded from the ICA procedure. Moreover, a *principal component analysis* (PCA) was applied to reduce the number of extracted components to 150. The *ICLabel* plugin was applied to the extracted components (Pion-Tonachini et al., 2019). Those components classified as ‘brain’ with a probability above 25%, and those classified as ‘noise’ for which ‘brain’ was the second most probable label and with a brain-to-noise ratio above 0.80 were retained. Selected components were confirmed or modified after visual inspection by expert scorers. Finally, ICA weights and transformation matrices were applied to the original, unfiltered recordings, and artifactual components were removed. Bad channels were interpolated using spherical splines (*pop_interp* function).

### Slow wave detection

For each trial, slow waves were automatically detected following methods similar to those described by (Avvenuti et al., 2020). First, the EEG recordings were filtered between 0.5 and 40 Hz and re-referenced to the average of the two mastoid electrodes. At each time point, the four most negative scalp EEG values were identified, the most negative value was discarded, and the remaining three were averaged to form a negative-going signal envelope. Finally, the signal envelope was filtered between 0.5 and 4 Hz before applying a slow-wave detection procedure based on half-wave zero-crossings (Riedner et al., 2007; Siclari et al., 2014). We selected negative half-waves with a duration between 0.25 and 1.25 seconds. While the negative-going signal envelope allows the detection of potential slow waves regardless of their amplitude and scalp location, the signal may become relatively different from the one recorded at the level of individual electrodes. For this reason, slow waves were detected also at the level of individual channels and, for each slow wave detected on the envelope signal, we identified the channel in which the largest corresponding temporally overlapping slow wave was found. For this representative wave, we extracted the overall negative amplitude (in microvolts, µV) and the lag relative to the stimulation event (in seconds).

### Trial selection

Analyses of auditory stimulation focused on trials containing an evoked K-complex, allowing variability in the associated cortical response to be examined among trials sharing an identifiable electrophysiological component. This focus was consistent with the acquisition protocol, in which awakenings were targeted to online-detected K-complexes. Consequently, stimulation trials without an offline-confirmed K-complex were sparsely represented among the collected awakenings and did not constitute a systematically sampled comparison condition.

For each awakening, EEG segments were extracted from −4 to 0 s and from 0 to 4 s relative to stimulus onset or the corresponding reference time in control trials (Figure 1). Trials were retained only when the complete 4-s post-event window preceded alarm onset (2,000 data points). Stimulation trials were further included only if a slow wave was observed shortly after stimulation, defined as having a maximum negative peak exceeding 20 µV and occurring within 0.1 to 1.75 seconds of stimulus onset. These thresholds were applied to minimize inclusion of non-evoked brain activity as stimulus responses. The post-stimulus window intentionally included the evoked K-complex and its accompanying activity. Changes in aperiodic spectral slope therefore characterized variation in the overall K-complex-containing response and could reflect contributions from both the evoked waveform and the associated cortical activity.

Our analyses focused on two regions of interest (ROIs), a frontal and a parietal ROI, each comprising 25 electrodes. These regions were selected based on previous evidence linking frontal and posterior cortical activity to subjective sleep depth, dream recall, and the perceptual versus thought-like quality of conscious experiences (Lecci et al., 2020; Michalak et al., 2026; Siclari et al., 2017; Stephan et al., 2021). The frontal ROI was also chosen because evoked slow waves typically show their maximal expression over fronto-central regions (Grollero et al., 2025).

### Aperiodic slope estimation

Spectral features were extracted from the pre-processed, average-reference EEG data using methods adapted from (Rosenblum et al., 2022), to maximize the robustness of the resulting estimates. The signal was decomposed into its aperiodic and oscillatory components using the irregularly resampled auto-spectral analysis (*IRASA*; Wen & Liu, 2016) toolbox implemented in *FieldTrip* (revision 20230118; Oostenveld et al., 2011). Specifically, we applied the *ft_freqanalysis* function to each data segment, with *cfg.method = ’irasa’* and *cfg.output* = *’fractal’* to extract the aperiodic component of the power spectrum. For each ROI, spectra were summarized using the median across channels. Aperiodic spectral slopes were then estimated for every pre- and post-stimulation period separately. Before fitting, spectra were interpolated onto an evenly spaced log-frequency grid. A robust linear regression was subsequently fitted to the log-transformed spectra within each frequency range using a Huber M-estimator (*robustfit* in MATLAB). To reduce the influence of residual oscillatory peaks on the estimation of the aperiodic component, the dependent variable at each frequency was defined as the pointwise minimum of the log-transformed IRASA fractal spectrum and the log-transformed original power spectrum. The slope of the resulting robust linear fit provided the estimate of the aperiodic spectral exponent (Figures S2-S3).

Aperiodic slopes were computed across three frequency ranges: low (2–20 Hz), high (30–45 Hz), and broadband (2–45 Hz). Separate low- and high-frequency fits characterized spectral decay over different portions of the spectrum, whereas the broadband fit summarized spectral decay across the full analyzed range. Positive slope estimates were excluded, as the power-law component of the EEG spectrum is expected to decrease with increasing frequency in log-log space, and positive values likely reflect residual oscillatory activity or inaccurate decomposition of the power spectrum. Retained negative regression coefficients were sign-inverted and expressed as positive aperiodic spectral exponents. Larger values therefore indicate steeper spectral decay. Changes were calculated as the post-event minus pre-event exponent and are denoted ΔSlope throughout (ΔS = slope_post − slope_pre): positive values indicate steepening and negative values indicate flattening.

### Control power analyses

To assess whether associations between aperiodic slope changes and subjective experience persisted after accounting for oscillatory activity in the low- and high-frequency ranges, we additionally quantified delta (0.5–4 Hz) and gamma (30–45 Hz) power. For this purpose, the oscillatory component of the power spectrum was obtained using IRASA by subtracting the estimated aperiodic component from the original power spectral density. Delta and gamma power were then calculated by integrating the resulting oscillatory spectrum within the corresponding frequency ranges over the same 4-s post-stimulus interval used for aperiodic slope estimation. Analyses were performed on average-referenced EEG, and values were averaged across the 25 electrodes comprising each of the frontal and parietal ROIs used for aperiodic slope estimation.

### Statistical analyses

Changes in aperiodic slope were compared between auditory stimulation trials containing an evoked K-complex and sham (no-stimulation) trials. For each participant, ΔSlope was averaged separately within each condition, and the resulting participant-level means were compared using paired-samples t-tests. The distributions of within-participant differences were assessed using Lilliefors’ test. Analyses were performed separately for each frequency range and ROI.

We first tested whether subjective reports differed between awakenings preceded by auditory stimulation with an evoked K-complex and awakenings without preceding stimulation. These comparisons used generalized linear mixed-effects models implemented with the *fitglme* function in MATLAB (R2022b, version 9.13). Condition (stimulation vs. sham), time of night, and experimental night were included as fixed effects, with random intercepts for participant and for experimental night nested within participant:

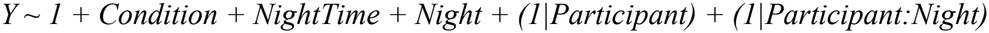

Within auditory stimulation trials containing an evoked K-complex, we examined associations between ΔSlope and subjective reports. Separate models were fitted for each frequency range and ROI, with ΔSlope as the predictor of interest and the same covariates and random-intercept structure:

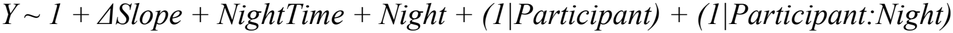

In all models, time of night was expressed as the time of awakening in hours relative to midnight, whereas experimental night (1–4, categorical) was included as a fixed effect to account for potential habituation across successive laboratory nights. Participant and night within participant were included as random intercepts to account for repeated observations within participants and individual experimental nights. Models examining perceived sleep depth and sleepiness were fitted assuming a normal distribution. Conscious-experience report types were examined through pairwise comparisons between report categories: CE-CEWR, CE-NCE, CEWR-NCE. For each comparison, trials belonging to the two categories of interest were coded as a binary outcome and modeled using a binomial distribution.

Associations meeting the primary significance criterion were further examined in follow-up models incorporating additional electrophysiological covariates. Evoked K-complex amplitude, post-stimulus delta power, and post-stimulus gamma power were included in separate models. These models assessed whether the association between ΔSlope and subjective reports persisted after adjustment for the specified measures. Moreover, to investigate whether similar associations between spontaneous changes in aperiodic activity and subjective experience could be observed in the absence of sensory stimulation, we repeated the analyses in sham trials for the outcome, frequency-range, and ROI combinations showing significant associations in auditory stimulation trials.

To account for testing across the two predefined ROIs, P-values were Bonferroni-corrected across the frontal and parietal ROIs within each frequency range. We reported corrected P-values in the main text, and uncorrected values in tables.

### Data and code availability

The data supporting the findings of this study are provided with the article as Supplementary Data. Analysis code used to reproduce the results reported in this study is publicly available on GitHub at https://github.com/leisalv/AperiodicDreams. AI-based coding assistants (Copilot, ChatGPT and Claude) were used for code debugging, documentation, and cleaning of the custom analysis scripts. All analytical decisions and the final code logic were designed and verified by the authors, who take full responsibility for the code.

## Results

### Data exclusion and final sample

A total of 25 healthy adults (12 female, 13 male; mean age = 26.6 ± 4.8 years) completed four overnight sessions, during which 922 awakenings/trials were collected across 100 nights. Of these, 61 trials (6.6%) were excluded because they were not confirmed offline as occurring during N2 sleep, and 75 (8.1%) because less than 4-s of data were available between stimulus onset and the awakening alarm. This resulted in 786 valid trials, comprising 554 stimulation and 232 sham trials.

Among the stimulation trials followed by an awakening, a further 59 were excluded because they did not meet the offline criteria for an evoked K-complex: 37 trials (6.7% of stimulation trials) lacked a detectable slow wave, and 22 (4.0%) had a negative peak amplitude below 20 µV. The resulting dataset comprised 727 trials, including 495 stimulation trials with an evoked slow wave and 232 sham trials (9.3 ± 1.8 per participant; range 5–13). Of the stimulation trials, 218 involved auditory, 170 tactile, and 107 visual stimulation (Supplementary Figure S1). As the present study focused specifically on cortical dynamics associated with auditory-evoked slow waves, subsequent analyses were restricted to the 218 auditory stimulation trials (8.7 ± 2.0 per participant; range 6– 13).

Finally, aperiodic fits yielding a positive spectral slope were discarded. This affected only the high-frequency range (30–45 Hz), in which the pre-to-post change could not be computed for 8 frontal and 5 parietal estimates in auditory trials (11 of 218 trials; 5.1%), and for 4 frontal and 5 parietal estimates in sham trials (9 of 232 trials; 3.9%).

### Aperiodic spectral changes associated with auditory-evoked K-complexes

We first compared changes in aperiodic spectral slope between auditory stimulation trials containing an evoked K-complex and sham trials during N2 sleep (Supplementary Figures S2-3). Auditory stimulation was associated with a pronounced steepening of the aperiodic spectrum in the high-frequency range (30–45 Hz), both in the frontal (t_(24)_ = 6.92, P = 7.43 × 10⁻⁷) and parietal ROI (t_(24)_ = 6.35, P = 2.88 × 10⁻⁶; Figure 2). A significant increase was also observed in the broadband range (2–45 Hz) in the frontal ROI (t_(24)_ = 2.44, P = 0.045), but not in the parietal ROI (t_(24)_ = 0.40, P = 1.00). No significant effects were observed in the low-frequency range (2–20 Hz; frontal: t_(24)_ = 0.51, P = 1.00; parietal: t_(24)_ = −1.32, P = 0.397). These findings indicate that auditory stimulation trials containing an evoked K-complex were characterized by greater aperiodic spectral steepening than sham trials, particularly in the high-frequency range.

**Figure 2.**
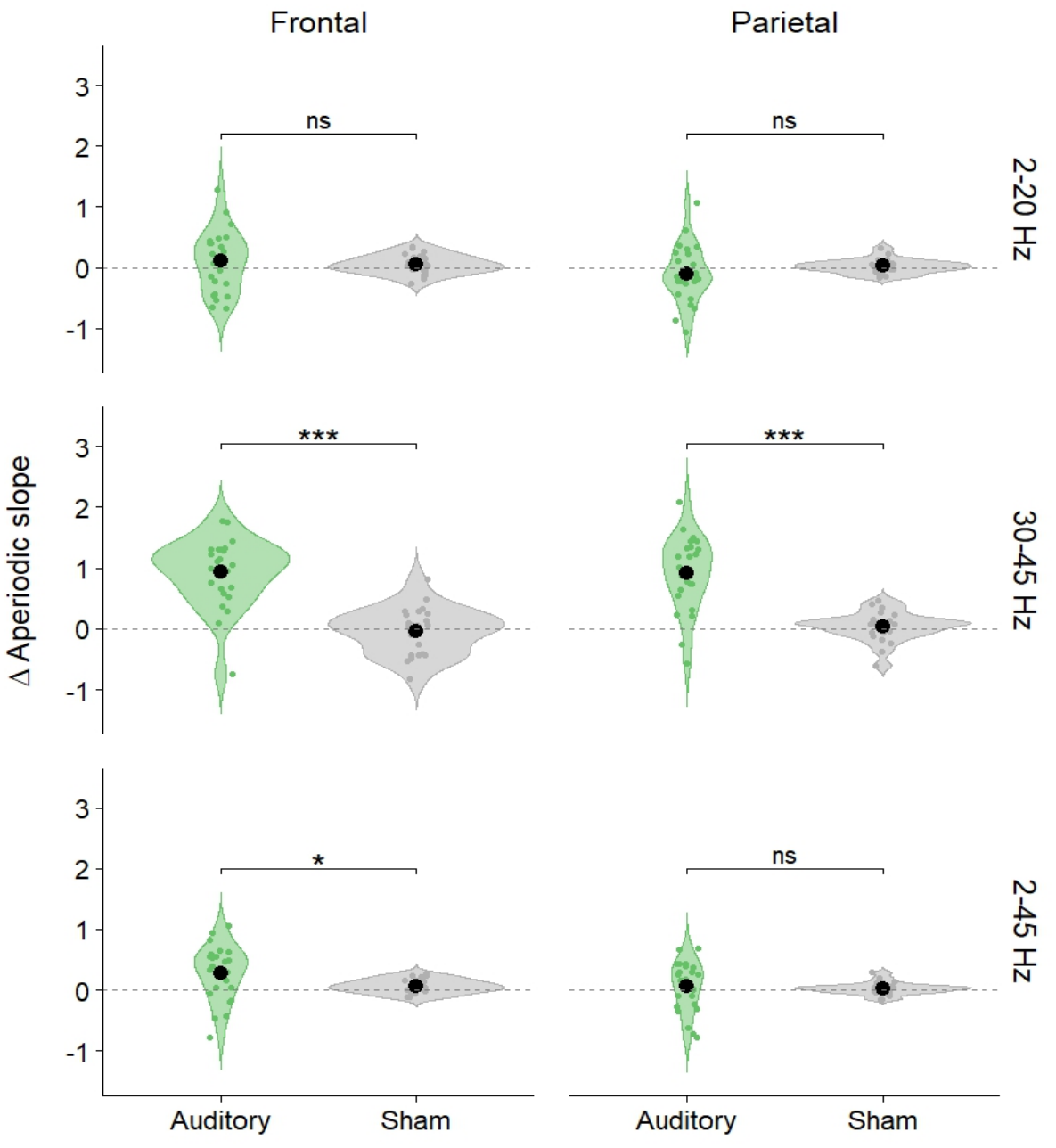
Spectral slope changes associated with auditory-evoked K-complexes. Raincloud plots showing changes in aperiodic slope (ΔSlope) following auditory stimulation (green) and sham trials (gray) in frontal and parietal regions of interest. Results are shown separately for the low-frequency (2–20 Hz; top), high-frequency (30–45 Hz; middle), and broadband (2–45 Hz; bottom) ranges. Green and gray dots represent individual participants, black dots represent mean values. Auditory trials included an offline-confirmed evoked K-complex, whereas sham trials involved no auditory stimulus and were not selected according to the presence or absence of spontaneous K-complexes. ΔSlope was calculated as the post-stimulus minus pre-stimulus aperiodic slope, such that positive values indicate a steepening of the aperiodic spectrum following stimulation. Brackets indicate outcomes of paired t-tests between auditory and sham trials; significance levels reflect Bonferroni correction across the two regions of interest within each frequency range. *p < 0.05; **p < 0.001; ns, not significant.

### K-complex-related spectral slope changes predict subjective sleep depth and sleepiness

We next examined whether subjective sleep depth and sleepiness differed between awakenings preceded by auditory stimulation with an evoked K-complex and sham awakenings. Neither perceived sleep depth (β = 0.03, SE = 0.03, DF = 444, CI = [−0.02, 0.08], P = 0.274) nor sleepiness (β = 0.03, SE = 0.02, DF = 444, CI = [−0.01, 0.08], P = 0.118) differed significantly between conditions. We then investigated whether variability in the aperiodic response among auditory trials containing an evoked K-complex was associated with these subjective measures.

Greater auditory-induced increases (i.e., pre-to-post-trial steepening) in broadband aperiodic slope (2–45 Hz) were associated with higher perceived sleep depth in both the frontal (P = 0.012) and parietal ROIs (P = 0.0036; Figure 3, Table 1). No corresponding associations between spontaneous aperiodic slope changes and perceived sleep depth were observed in sham trials (frontal: β=0.06, P=0.72; parietal: β=−0.07, P=0.74). In the low-frequency range (2–20 Hz), the association was not significant in the frontal ROI (P = 0.12), while a positive association in the parietal ROI did not survive correction for multiple comparisons (P = 0.068). No associations were observed in the high-frequency range (30–45 Hz; frontal, P = 0.82; parietal, P = 1.00). The identified broadband associations remained significant after controlling for evoked slow-wave amplitude (frontal: β = 0.39, P = 0.003; parietal: β = 0.46, P = 0.001), regional gamma power (frontal: β = 0.39, P = 0.004; parietal: β = 0.45, P = 0.003), and regional delta power (frontal: β = 0.50, P = 0.002; parietal: β = 0.38, P = 0.017).

**Figure 3.**
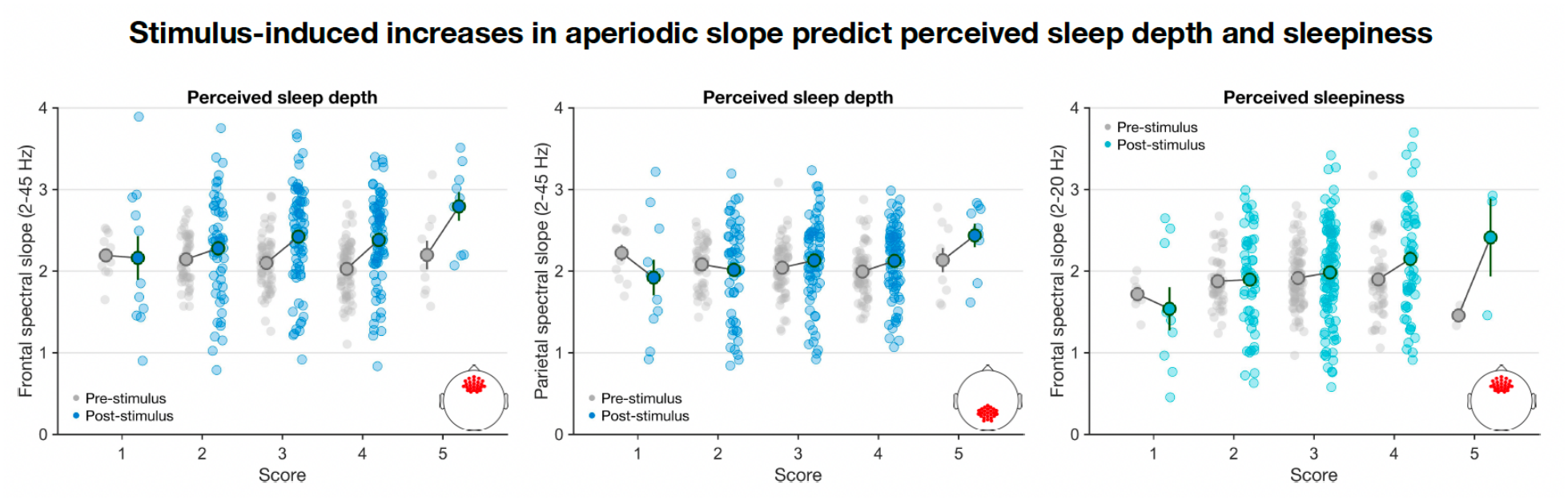
Spectral slope changes associated with auditory-evoked K-complexes predict subjective sleep depth and sleepiness ratings. The left and center panels show the relationship between subjective sleep depth and broadband (2–45 Hz) aperiodic slope values in the frontal and parietal regions, respectively, during auditory stimulation trials. The right panel shows the relationship between perceived sleepiness and low-frequency (2-20 Hz) aperiodic slope values in the frontal region. Gray symbols represent pre-stimulus slope values, whereas blue/cyan symbols represent post-stimulus slope values. Small dots indicate individual trials, and larger circles with error bars represent mean ± SEM for each sleep depth rating. Subjective sleep depth was assessed on a 5-point scale ranging from 1 (“completely awake”) to 5 (“deeply asleep”). Perceived sleepiness was assessed on a 5-point scale ranging from 1 (“not sleepy at all”) to 5 (“extremely sleepy”). Mixed-effects generalized linear models revealed that larger auditory-induced increases in broadband slope were associated with higher subjective sleep depth ratings in both frontal and parietal regions (Table 1). These associations remained significant after correction for multiple comparisons and after controlling for slow-wave amplitude and post-stimulus oscillatory power measures.

**Table 1.** Associations between auditory-induced spectral slope changes and subjective ratings of sleep depth and sleepiness. Results from generalized linear mixed-effects models (GLMEs) testing whether trial-to-trial changes in aperiodic slope (ΔSlope) predicted perceived sleep depth and sleepiness following auditory stimulation. Separate models were fitted for the frontal and parietal regions of interest (ROIs) and for each frequency range (full: 2–45 Hz; low: 2–20 Hz; high: 30–45 Hz). Reported values correspond to regression coefficients (β), standard errors (SE), t statistics, degrees of freedom (DF), uncorrected p-values, and 95% confidence intervals (CI). Positive coefficients indicate that greater stimulation-induced steepening of the aperiodic spectrum was associated with higher subjective ratings. Effects surviving Bonferroni correction across the two ROIs within each frequency range (P < 0.025, uncorrected) are highlighted in bold.

| **Band** | **ROI** | **β** | **SE** | **tStat** | **DF** | **P (raw)** | **CI-low** | **CI-high** |
|---|---|---|---|---|---|---|---|---|
| **Perceived sleep depth** |  |  |  |  |  |  |  |  |
| Full | **Frontal** | **0.3449** | **0.1241** | **2.7802** | **212** | **0.0059** | **0.1004** | **0.5895** |
|  | **Parietal** | **0.4443** | **0.1406** | **3.1588** | **212** | **0.0018** | **0.1670** | **0.7215** |
| High | Frontal | -0.0452 | 0.0549 | -0.8230 | 204 | 0.4115 | -0.1534 | 0.0630 |
|  | Parietal | -0.0133 | 0.0565 | -0.2353 | 207 | 0.8142 | -0.1246 | 0.0980 |
| Low | Frontal | 0.1975 | 0.1035 | 1.9087 | 212 | 0.0577 | -0.0065 | 0.4015 |
|  | Parietal | 0.2371 | 0.1110 | 2.1355 | 212 | 0.0339 | 0.0182 | 0.4559 |
| **Perceived sleepiness** |  |  |  |  |  |  |  |  |
| Full | Frontal | 0.1518 | 0.1115 | 1.3610 | 212 | 0.1750 | -0.0681 | 0.3716 |
|  | Parietal | 0.1201 | 0.1269 | 0.9460 | 212 | 0.3452 | -0.1301 | 0.3702 |
| High | Frontal | -0.0469 | 0.0469 | -0.9989 | 204 | 0.3190 | -0.1394 | 0.0457 |
|  | Parietal | -0.0298 | 0.0483 | -0.6178 | 207 | 0.5374 | -0.1250 | 0.0654 |
| Low | **Frontal** | **0.2033** | **0.0899** | **2.2621** | **212** | **0.0247** | **0.0261** | **0.3804** |
|  | Parietal | 0.1788 | 0.0967 | 1.8501 | 212 | 0.0657 | -0.0117 | 0.3694 |

Analyses of sleepiness perceived upon awakening further revealed that greater auditory-induced increases in low-frequency aperiodic slope were associated with higher sleepiness ratings in the frontal ROI (β = 0.20, P = 0.049). Such an effect was not found in sham trials (β=−0.01, P=0.92). No significant association was observed in the parietal ROI (β = 0.18, P = 0.13), nor were significant associations observed in the broadband or high-frequency ranges (all corrected P > 0.05). The frontal low-frequency association remained significant after controlling for slow-wave amplitude (β = 0.21, P = 0.022) or post-stimulus gamma power (β = 0.21, P = 0.022), but not after controlling for post-stimulus delta power (β = 0.19, P = 0.088), suggesting that the relationship between aperiodic slope changes and perceived sleepiness was partly accounted for by post-stimulus delta activity.

Overall, these findings indicate that the magnitude of K-complex-related changes in aperiodic activity predicts subsequent subjective experience. In particular, broadband spectral steepening was consistently associated with greater perceived sleep depth across frontal and parietal regions, whereas its association with perceived sleepiness was weaker and restricted to the low-frequency range in the frontal ROI.

### Aperiodic slope changes associated with auditory-evoked K-complexes predict dream recall

Next, we investigated whether auditory-induced K-complexes and the associated changes in aperiodic activity were related to the occurrence and recallability of conscious experiences reported upon awakening.

The distribution of conscious experience report categories did not differ significantly between auditory stimulation trials containing an evoked K-complex and sham trials (CE vs. CEWR: β = -0.09, SE = 0.08, DF = 332, CI = [-0.25, 0.06], P = 0.243; CE vs. NCE: β = -0.06, SE = 0.09, DF = 308, CI = [-0.23, 0.11], P = 0.483; CEWR vs. NCE: β = 0.06, SE = 0.09, DF = 242, CI = [-0.13, 0.24], P = 0.536). We also examined whether trial-to-trial variability in auditory-induced ΔSlope was associated with conscious report category. No significant associations were observed for either the CE versus NCE or CEWR versus NCE comparisons across frequency ranges and ROIs (P > 0.05), indicating that auditory-induced changes in aperiodic activity were not associated with the presence versus absence of a conscious experience. In contrast, ΔSlope was associated with the recallability of conscious content, as assessed by the CE versus CEWR comparison. In the high-frequency range (30–45 Hz), greater frontal slope increases were associated with a lower likelihood of content recall (β = −0.42, P = 0.032; Figure 4, Table 2). In the low-frequency range (2–20 Hz), greater parietal slope decreases were also associated with a lower likelihood of content recall (β = 0.84, P = 0.037). A corresponding low-frequency effect in the frontal ROI did not survive correction for multiple comparisons (β = 0.62, P = 0.094), and no significant effects were observed in the broadband range (all corrected P > 0.05). Neither of the significant associations was observed in sham trials (high-frequency frontal: β=0.01, P=0.96; low-frequency parietal: β=−0.59, P=0.24)

**Figure 4.**
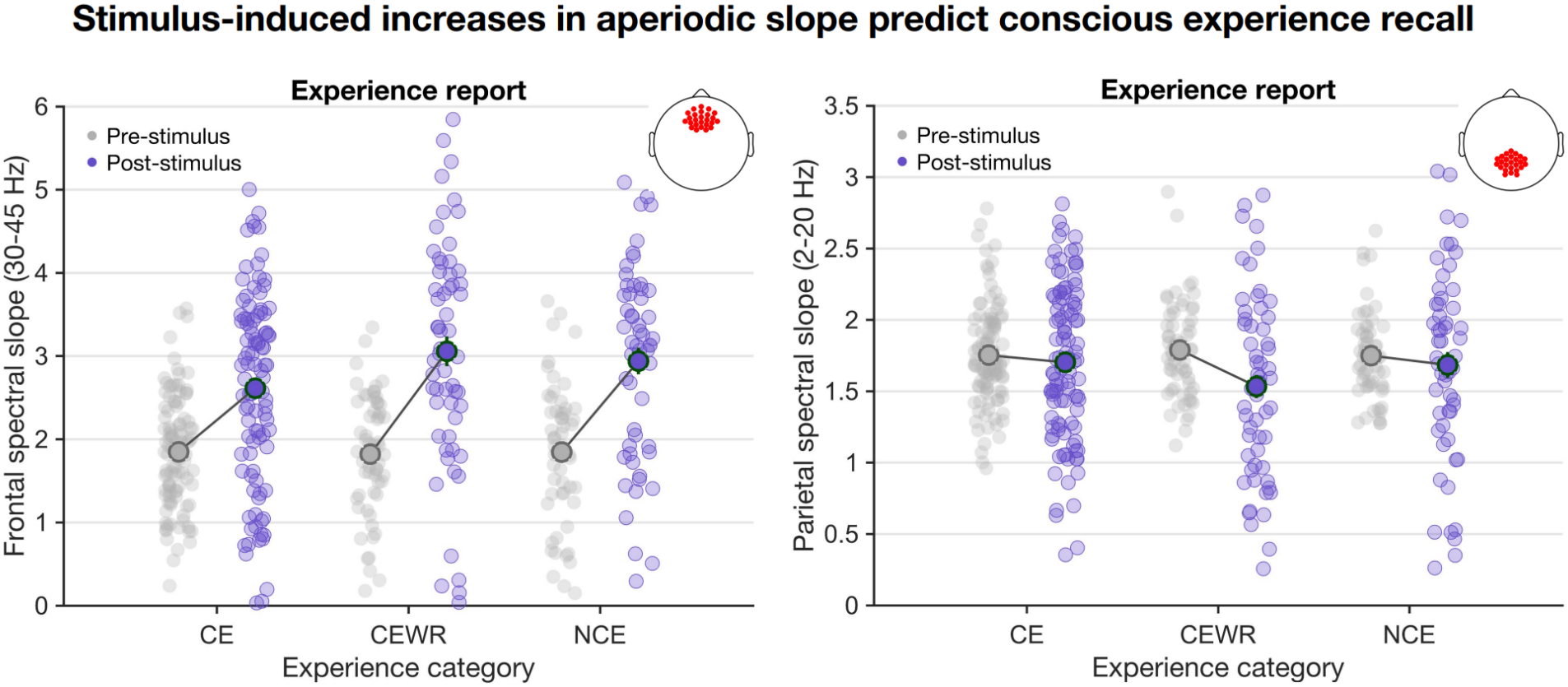
Spectral slope changes associated with auditory-evoked K-complexes predict conscious experience recall. Aperiodic slope values before and after auditory stimulation are shown as a function of conscious experience report category for the frontal (left) and parietal (right) regions of interest (ROIs). Reports were classified as conscious experiences with recall of content (CE), conscious experiences without recall of content (CEWR), or no conscious experience (NCE). The frontal panel shows high-frequency (30–45 Hz) slope values, whereas the parietal panel shows low-frequency (2–20 Hz) slope values. Gray symbols represent pre-stimulus values and purple symbols represent post-stimulus values. Small dots represent individual trials, while larger circles with error bars represent mean ± SEM for each report category. Lines connect the corresponding pre- and post-stimulus means. Greater auditory-induced increases in frontal high-frequency slope were associated with a lower likelihood of content recall, whereas greater decreases in parietal low-frequency slope were associated with a lower likelihood of content recall. No significant associations were observed for comparisons involving the presence versus absence of conscious experience (Table 2). For visualization purposes, pre- and post-stimulus slope values are shown separately, whereas statistical analyses were performed on the stimulus-induced change in aperiodic slope (ΔSlope).

**Table 2.** Associations between auditory-induced spectral slope changes (ΔSlope) and conscious experience recall. Results from generalized linear mixed-effects models (GLMEs) testing whether trial-to-trial ΔSlope predicted changes in subjective experience (CE: conscious experience; CEWR: conscious experience without recall of content; NCE: no conscious experience). Separate models were fitted for the frontal and parietal regions of interest (ROIs) and for each frequency range (full: 2–45 Hz; low: 2–20 Hz; high: 30–45 Hz). Reported values correspond to regression coefficients (β), standard errors (SE), t statistics, degrees of freedom (DF), uncorrected p-values, and 95% confidence intervals (CI). Positive coefficients indicate that greater aperiodic slope steepening was associated with higher odds of the report category coded as the positive outcome. Effects surviving Bonferroni correction across the two ROIs within each frequency range (P < 0.025, uncorrected) are highlighted in bold.

| **Band** | **ROI** | **β** | **SE** | **tStat** | **DF** | **p-value** | **CI-low** | **CI-high** |
|---|---|---|---|---|---|---|---|---|
| **CE vs. CEWR** |  |  |  |  |  |  |  |  |
| Full | Frontal | 0.4344 | 0.3711 | 1.1705 | 157 | 0.2436 | -0.2986 | 1.1674 |
|  | Parietal | 0.5308 | 0.4266 | 1.2444 | 157 | 0.2152 | -0.3117 | 1.3733 |
| High | **Frontal** | **-0.4217** | **0.1727** | **-2.4421** | **150** | **0.0158** | **-0.7630** | **-0.0805** |
|  | Parietal | -0.1110 | 0.1633 | -0.6794 | 153 | 0.4979 | -0.4336 | 0.2117 |
| Low | Frontal | 0.6225 | 0.3110 | 2.0016 | 157 | 0.0470 | 0.0082 | 1.2369 |
|  | **Parietal** | **0.8372** | **0.3523** | **2.3766** | **157** | **0.0187** | **0.1414** | **1.5330** |
| **CE vs. NCE** |  |  |  |  |  |  |  |  |
| Full | Frontal | -0.0324 | 0.3816 | -0.0850 | 152 | 0.9324 | -0.7863 | 0.7215 |
|  | Parietal | -0.0888 | 0.4229 | -0.2099 | 152 | 0.8340 | -0.9243 | 0.7467 |
| High | Frontal | -0.2062 | 0.1853 | -1.1128 | 147 | 0.2676 | -0.5725 | 0.1600 |
|  | Parietal | -0.2090 | 0.1859 | -1.1242 | 147 | 0.2628 | -0.5764 | 0.1584 |
| Low | Frontal | 0.0758 | 0.3206 | 0.2366 | 152 | 0.8133 | -0.5576 | 0.7092 |
|  | Parietal | 0.0541 | 0.3334 | 0.1623 | 152 | 0.8713 | -0.6046 | 0.7128 |
| **CEWR vs. NCE** |  |  |  |  |  |  |  |  |
| Full | Frontal | -0.5051 | 0.5298 | -0.9535 | 109 | 0.3425 | -1.5552 | 0.5449 |
|  | Parietal | -0.6328 | 0.5857 | -1.0805 | 109 | 0.2823 | -1.7936 | 0.5279 |
| High | Frontal | 0.3344 | 0.2174 | 1.5384 | 105 | 0.1270 | -0.0966 | 0.7655 |
|  | Parietal | 0.0935 | 0.2322 | 0.4026 | 108 | 0.6880 | -0.3667 | 0.5537 |
| Low | Frontal | -0.6719 | 0.4462 | -1.5057 | 109 | 0.1350 | -1.5562 | 0.2125 |
|  | Parietal | -0.9319 | 0.4755 | -1.9599 | 109 | 0.0526 | -1.8744 | 0.0105 |

Control analyses indicated that the associations of content recall with high-frequency frontal and low-frequency parietal ΔSlope remained significant after controlling for evoked slow-wave amplitude (high-frequency frontal: β = -0.42, P = 0.017; low-frequency parietal: β = 0.85, P = 0.017), post-stimulus delta power (high-frequency frontal: β = -0.42, P = 0.015; low-frequency parietal: β = 1.14, P = 0.004), and post-stimulus gamma power (high-frequency frontal: β = -0.42, P = 0.015; low-frequency parietal: β = 0.83, P = 0.024).

Together, these findings indicate that K-complex-related changes in aperiodic activity were associated with the recallability, rather than the occurrence, of conscious experiences. Specifically, greater high-frequency slope increases in frontal regions and greater low-frequency slope decreases in parietal regions were associated with a greater likelihood of reporting the impression of having dreamt without being able to recall the content of the experience.

### Aperiodic slope changes associated with auditory-evoked K-complexes predict the perceptual quality of conscious experiences

Finally, we examined whether auditory stimulation and the associated changes in aperiodic activity were related to the qualitative characteristics of conscious experiences. We focused on ratings of vividness and the perceptual–thought-like dimension of experience, the latter ranging from predominantly thought-like to predominantly perceptual experiences.

Compared with sham awakenings, auditory stimulation trials containing an evoked K-complex were associated with higher ratings on the perceptual–thought-like scale, indicating more perceptual and less thought-like experiences (β = 0.10, SE = 0.05, DF = 193, CI = [0.002, 0.189], P = 0.045). No significant difference between conditions was observed for vividness (β = −0.02, SE = 0.04, DF = 192, CI = [−0.10, 0.06], P = 0.563).

Analyses of trial-to-trial variations in ΔSlope further revealed that greater slope increases in the frontal ROI were associated with higher perceptual-like ratings, indicating more perceptual and less thought-like experiences, in both the low-frequency (2–20 Hz; β = 0.49, p = .0058) and broadband ranges (2–45 Hz; β = 0.44, p = .045; Figure 5, Table 3). No significant associations were observed in the corresponding parietal ROIs or in the high-frequency range (all corrected P > 0.05). Neither of the significant associations was observed in sham trials (broadband: β=−0.24, P=0.44; low-frequency: β=−0.02, P=0.93). Further control analyses showed that the low-frequency frontal association remained significant after controlling for evoked slow-wave amplitude (β = 0.46, P = 0.006), post-stimulus delta power (β = 0.48, P = 0.014), or post-stimulus gamma power (β = 0.60, P = 0.0003). The broadband frontal association also remained significant after controlling for evoked slow-wave amplitude (β = 0.40, P = 0.049) or post-stimulus gamma power (β = 0.72, P = 0.0006), but not after controlling for post-stimulus delta power (β = 0.38, P = 0.115), suggesting that the broadband association was partly related to post-stimulus delta activity.

**Figure 5.**
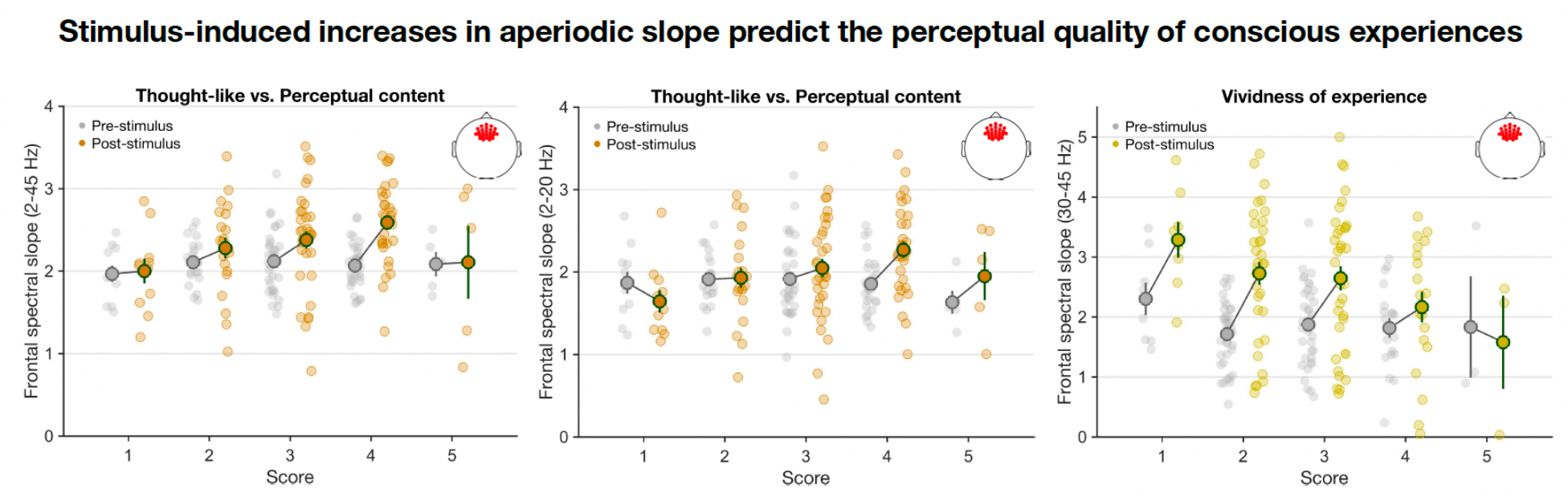
Spectral slope changes associated with auditory-evoked K-complexes predict qualitative features of conscious experience. Relationship between auditory-induced changes in frontal aperiodic slope and ratings of the perceptual–thought-like quality and vividness of conscious experiences. The left and middle panels show broadband (2–45 Hz) and low-frequency (2–20 Hz) slope values, respectively, as a function of perceptual–thought-like ratings, ranging from 1 (predominantly thought-like) to 5 (predominantly perceptual). The right panel shows high-frequency (30–45 Hz) slope values as a function of vividness ratings, ranging from 1 (least vivid) to 5 (most vivid). Gray symbols represent pre-stimulus slope values and orange symbols represent post-stimulus slope values. Small dots represent individual trials, while larger circles with error bars represent mean ± SEM for each rating level. Greater auditory-induced increases in broadband and low-frequency frontal slope were associated with more perceptual and less thought-like experiences, whereas greater increases in high-frequency frontal slope were associated with lower vividness. For visualization purposes, pre- and post-stimulus slope values are shown separately, whereas statistical analyses were performed on the stimulus-induced change in aperiodic slope (ΔSlope).

**Table 3.** Associations between auditory-induced spectral slope changes and the phenomenology of conscious experience. Results from generalized linear mixed-effects models (GLMEs) testing whether trial-to-trial changes in aperiodic slope (ΔSlope) predicted changes in experience phenomenology following auditory stimulation. Separate models were fitted for the frontal and parietal regions of interest (ROIs) and for each frequency range (full: 2–45 Hz; low: 2–20 Hz; high: 30–45 Hz). Reported values correspond to regression coefficients (β), standard errors (SE), t statistics, degrees of freedom (DF), uncorrected p-values, and 95% confidence intervals (CI). Positive coefficients indicate that greater stimulation-induced steepening of the aperiodic spectrum was associated with higher subjective ratings. Effects surviving Bonferroni correction across the two ROIs within each frequency range (P < 0.025, uncorrected) are highlighted in bold.

| **Band** | **ROI** | **β** | **SE** | **tStat** | **DF** | **p-value** | **CI-low** | **CI-high** |
|---|---|---|---|---|---|---|---|---|
| Thought-like vs Perc. |  |  |  |  |  |  |  |  |
| Full | **Frontal** | **0.4447** | **0.1920** | **2.3161** | **96** | **0.0227** | **0.0636** | **0.8258** |
|  | Parietal | 0.2826 | 0.2232 | 1.2662 | 96 | 0.2085 | -0.1604 | 0.7257 |
| High | Frontal | -0.0454 | 0.0988 | -0.4595 | 92 | 0.6470 | -0.2415 | 0.1508 |
|  | Parietal | -0.0094 | 0.0887 | -0.1056 | 92 | 0.9161 | -0.1856 | 0.1669 |
| Low | **Frontal** | **0.4920** | **0.1607** | **3.0609** | **96** | **0.0029** | **0.1730** | **0.8111** |
|  | Parietal | 0.3588 | 0.1808 | 1.9842 | 96 | 0.0501 | -0.0001 | 0.7178 |
| Vividness |  |  |  |  |  |  |  |  |
| Full | Frontal | -0.0937 | 0.1711 | -0.5480 | 96 | 0.5850 | -0.4333 | 0.2458 |
|  | Parietal | -0.0887 | 0.1963 | -0.4516 | 96 | 0.6526 | -0.4784 | 0.3011 |
| High | **Frontal** | **-0.2099** | **0.0850** | **-2.4704** | **92** | **0.0153** | **-0.3786** | **-0.0411** |
|  | Parietal | -0.0406 | 0.0782 | -0.5193 | 92 | 0.6048 | -0.1959 | 0.1147 |
| Low | Frontal | 0.0306 | 0.1468 | 0.2083 | 96 | 0.8354 | -0.2608 | 0.3220 |
|  | Parietal | 0.0202 | 0.1619 | 0.1247 | 96 | 0.9010 | -0.3012 | 0.3416 |

Aperiodic slope changes were also associated with the vividness of conscious experiences. Greater high-frequency (30–45 Hz) slope increases in the frontal ROI were associated with lower vividness ratings (β = −0.21, P = .031). This effect was not observed in sham trials (β=−0.14, P=0.12). No significant associations with vividness were observed in the parietal ROI or in the low-frequency or broadband ranges (all corrected P > .05). The high-frequency frontal association remained significant after controlling for evoked slow-wave amplitude (β = −0.21, P = 0.016), post-stimulus delta power (β = −0.21, P = 0.016), or post-stimulus gamma power (β = −0.21, P = 0.019).

Together, these findings indicate that K-complex-associated frontal aperiodic changes were associated with qualitative features of conscious experience. In particular, greater low-frequency slope increases were associated with a shift toward more perceptual and less thought-like experiences, whereas greater high-frequency slope increases were associated with reduced vividness.

## Discussion

We investigated how auditory-evoked K-complexes and associated changes in aperiodic cortical activity relate to subjective experience during N2 sleep. Compared with sham awakenings, auditory stimulation followed by an evoked K-complex was associated with more perceptual and less thought-like conscious experiences, but not with significant differences in perceived sleep depth, sleepiness, conscious experience recall, or vividness. Importantly, K-complex-containing responses exhibited substantial variability in aperiodic activity, with distinct patterns of slope changes associated with different dimensions of subjective experience. Together, these findings indicate that aperiodic cortical responses accompanying auditory-evoked K-complexes provide information about subjective experience beyond the mere occurrence of an identifiable slow-wave response.

### Aperiodic cortical responses associated with auditory-evoked K-complexes

The present analyses focused on auditory stimulation, which most reliably elicited slow waves and produced larger evoked responses than visual and tactile stimulation, consistent with the particularly strong responsiveness of the sleeping brain to auditory stimulation reported previously (Bellesi et al., 2014; Laurino et al., 2014).

Auditory-evoked slow waves were accompanied by highly variable changes in aperiodic activity, with the most consistent effect being a steepening of the high-frequency (30–45 Hz) slope, likely reflecting a transient shift toward reduced cortical excitation and increased inhibition (Brake et al., 2024; Donoghue et al., 2020; Gao et al., 2017). The substantial variability in the evoked response may reflect differences in the ongoing physiological state at the time of stimulation. Such states could influence both the cortical response to sensory input and the subjective experience subsequently reported, without requiring the response itself to modify conscious experience. Alternatively, different evoked responses could contribute to subsequent changes in cortical processing and experience. These possibilities are not mutually exclusive. Potential sources of variability include spontaneous fluctuations in cortical and neuromodulatory activity, such as infraslow fluctuations associated with sleep arousability (Osorio-Forero et al., 2025; Dimitriades et al., 2026; Lecci et al., 2017), as well as homeostatic and circadian influences (Halász, 2005, 2016; Nicholas et al., 2002; Plihal et al., 1996). Identifying the factors that determine the cortical response to sensory stimulation will be important for understanding, and ultimately predicting, its effects on subjective experience during sleep.

### Aperiodic responses are associated with perceived sleep depth and sleepiness

Within auditory stimulation trials, greater broadband slope steepening was associated with higher perceived sleep depth, with consistent associations across frontal and parietal regions. This finding is compatible with previous observations linking subjective sleep depth to markers of reduced cortical activation (Fasiello et al., 2024; Lecci et al., 2020; Michalak et al., 2026; Stephan et al., 2021). It further suggests that the electrophysiological response accompanying a K-complex may provide information about perceived sleep depth that is not captured by the occurrence of the slow wave alone.

Frontal aperiodic slope changes in the low-frequency range were also associated with perceived sleepiness upon awakening, although this association did not remain statistically significant after adjustment for post-stimulus delta power. The potential relevance of low-frequency activity to subjective sleepiness is supported by previous findings linking greater low-frequency EEG power during the transition to wakefulness to higher sleepiness ratings (Stephan et al., 2025). The limited overlap between the neural correlates of perceived sleep depth and sleepiness is consistent with our recent findings showing that, although related, these two dimensions exhibit partly distinct relationships with conscious experience and trajectories across the night (Michalak et al., 2026).

### Aperiodic responses are associated with conscious content recall

Associations between aperiodic slope changes and conscious report category were primarily observed when comparing conscious experiences with recalled content (CE) and reports indicating an experience without recall of its content (CEWR). No significant associations were detected in comparisons involving reports of no conscious experience (NCE). These findings suggest that the characteristics of the evoked cortical response may be particularly informative about the subsequent recallability of conscious content.

Notably, the associations differed across regions and frequency ranges. Greater frontal high-frequency slope steepening was associated with a lower likelihood of recalling conscious content, whereas greater parietal low-frequency slope steepening was associated with a higher likelihood of recall. These findings appear consistent with previous evidence implicating posterior cortical activity to the presence and perceptual characteristics of dreaming, and frontal cortical dynamics to processes supporting the encoding or subsequent retrieval of conscious contents (Siclari et al., 2017, 2018). Under this account, a stimulus-induced increase in posterior activation may facilitate the emergence or maintenance of conscious experience, whereas a concurrent reduction in frontal activation may impair the formation or retrieval of a stable memory trace. Such a dissociation could give rise to the feeling of having experienced something without being able to report its content.

Of note, previous studies have linked large-amplitude, widespread (type I) slow waves, including spontaneous K-complexes (Bergamo et al., 2026; Bernardi et al., 2018; Siclari et al., 2014), to increased dream recall (Siclari et al., 2018). These findings are not necessarily inconsistent with the present results, given that K-complexes are multiphasic events encompassing cortical down-states and subsequent activation-related components (Grollero et al., 2025; Siclari et al., 2018; Halász, 2005). Differences in the timing, composition, and physiological context of spontaneous and evoked responses may contribute to their distinct associations with dream recall. Future studies examining the temporal evolution of these components and their relationship with experience may help clarify this issue.

### Aperiodic responses are associated with the qualitative features of conscious experience

Our results indicate that subjective experiences reported following auditory stimulation leading to an evoked K-complex response tend to be more perceptual and less thought-like. Beyond this overall effect, trial-to-trial variations in the associated aperiodic changes were related to both the perceptual quality and vividness of conscious experience. Specifically, a steepening of the frontal low-frequency spectral slope, indicating stronger regional inhibition, was associated with more perceptual and less thought-like dream reports. A similar relationship was observed for broadband frontal slope changes, although this association was no longer significant after controlling for post-stimulus delta activity. This finding is broadly consistent with previous work linking frontal cortical activity to thought-like aspects of dreaming and posterior cortical activity to perceptual dream experiences (Perogamvros et al., 2017; Siclari et al., 2017). One possibility is that the cortical inhibition associated with evoked K-complexes transiently disrupts neural processes supporting reflective and abstract cognition, thereby favoring a more perceptual mode of experience. Alternatively, greater slope steepening may reflect a pre-existing frontal cortical state characterized by increased neuronal bistability and a greater propensity to generate slow waves, which could itself be associated with less thought-like conscious experiences.

Interestingly, greater frontal high-frequency slope steepening was also associated with reduced vividness. This finding parallels the association between greater high-frequency frontal steepening and reduced recallability of conscious content, suggesting that the two effects may reflect a common underlying process. One possibility is that greater slope steepening reflects reduced frontal cortical activation, which may limit access to ongoing conscious content (Siclari et al., 2017), resulting in poorer recall and, when content is reported, a subjective impression of reduced vividness. Alternatively, frontal activity may contribute directly to the richness or vividness of ongoing experience, such that reduced activation results in less vivid conscious contents that are also less accessible upon awakening. These possibilities are not mutually exclusive, and the present findings cannot distinguish between them.

### Limitations and Future Directions

Our findings should be interpreted in light of several considerations. First, analyses were restricted to auditory stimulation, which provided the largest number of trials and the most reliable and pronounced evoked slow-wave responses. Therefore, the extent to which the observed relationships between aperiodic activity and subjective experience generalize to other sensory modalities remains to be established.

Second, the experimental protocol was designed to obtain awakenings following recognizable stimulus-evoked K-complexes. Consequently, these trials were not a representative sample of all auditory stimulus presentations. Although sham trials followed the same timing and awakening procedure, they were not selected according to the presence or absence of spontaneous K-complexes. Thus, comparisons between auditory and sham trials cannot isolate the contribution of the evoked K-complex from that of the auditory stimulus.

Finally, we observed substantial trial-to-trial variability in cortical responses to sensory stimulation, but the factors underlying this variability remain unclear. Spontaneous fluctuations in cortical and neuromodulatory states represent plausible contributors, although their role was not directly investigated, as our paradigm, with a single stimulus followed by awakening, was not designed to investigate such state-dependent differences in sensory responsiveness. Future studies systematically probing sensory responsiveness across different phases of ongoing brain activity may help clarify the origins of this variability.

## Conclusions

This study demonstrates that auditory-evoked K-complexes are accompanied by variable aperiodic cortical responses associated with multiple dimensions of subjective experience during NREM sleep. Although auditory stimulation followed by an evoked K-complex was associated with more perceptual and less thought-like experiences compared with sham trials, the characteristics of the accompanying cortical response provided additional information about perceived sleep depth, sleepiness, recallability, and vividness. These findings highlight the potential of sensory perturbations to probe the neural dynamics associated with subjective experience during sleep. Determining whether such responses merely reflect ongoing brain states or actively contribute to shaping conscious experience will require further investigation.

## Author Contributions

Conceptualization: G.B., L.S., Y.R., M.D.; Investigation: D.M., A.M., D.B., F.P., I.D.C., V.E., B.P.; Methodology: Y.R., L.S., D.M.; Formal analysis: L.S., D.M., G.B.; Visualization: L.S., G.B.; Supervision: G.B., M.D.; Funding acquisition: G.B.; Project administration: G.B; Data curation: A.M., D.M., F.P., V.E., G.B.; Writing—original draft: L.S., G.B.; Writing—review and editing: All authors.

## Acknowledgments

This work was supported by an ERC Starting Grant (#948891; to G.B.) and a FARE2020 grant (#R2049C8YN3; to G.B.) of the Italian Ministry of University and Research (MUR). V.E. is supported by the Alexander von Humboldt Research Foundation.

