## Supplementary Materials for "Aperiodic cortical responses associated with auditory-evoked K-complexes predict subjective experience during NREM sleep"

**Correspondence:**
* Email: leila.salvesen@imtlucca.it
** Email: giulio.bernardi@imtlucca.it

### Figure S1

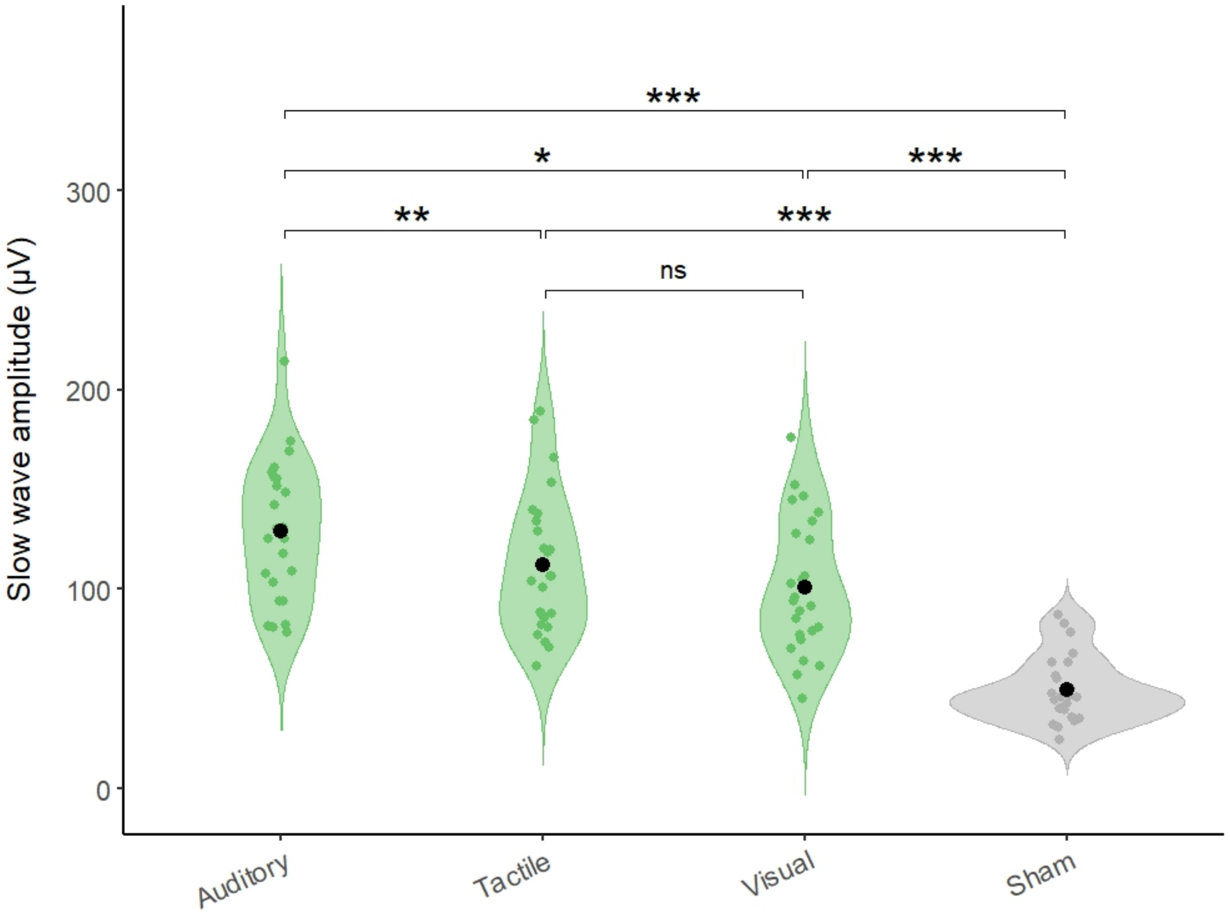


*Figure S1. Evoked slow-wave amplitude across sensory stimulation modalities. Violin plots showing the amplitude of evoked slow waves following auditory, tactile, and visual stimulation, together with slow-wave amplitude during sham trials. Coloured dots represent individual participants, and black dots represent group means. Auditory stimulation elicited significantly larger slow waves than tactile and visual stimulation, whereas no significant difference was observed between tactile and visual stimulation. All stimulation modalities were associated with larger slow-wave amplitudes than sham trials. Brackets indicate pairwise comparisons ($p < .05$, *$p < .01$, **$p < .001$; ns, not significant).*

### Figure S2

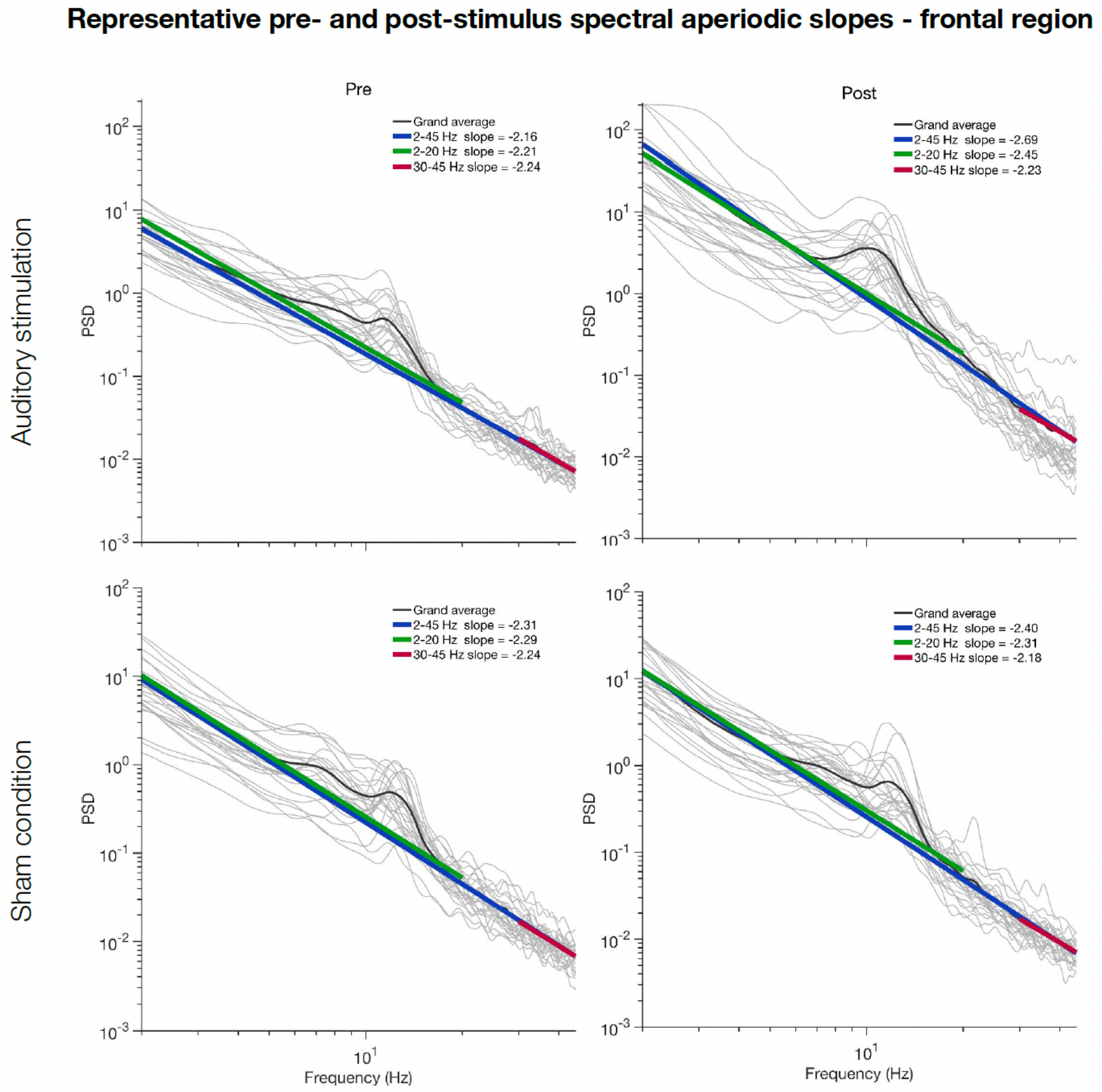



*Figure S2. Representative spectral slope estimates. Representative power spectral density (PSD) profiles before (left) and after (right) stimulation for auditory stimulation trials (top) and sham trials (bottom) in the frontal region of interest. Thin gray lines show electrode-level spectra and thick solid black lines show the grand-average spectrum. Colored lines indicate linear fits used to characterize the aperiodic spectral slope across the full (2–45 Hz; blue), low-frequency (2–20 Hz; green), and high-frequency (30–45 Hz; red) ranges; corresponding slope estimates are reported in each panel.*

### Figure S3

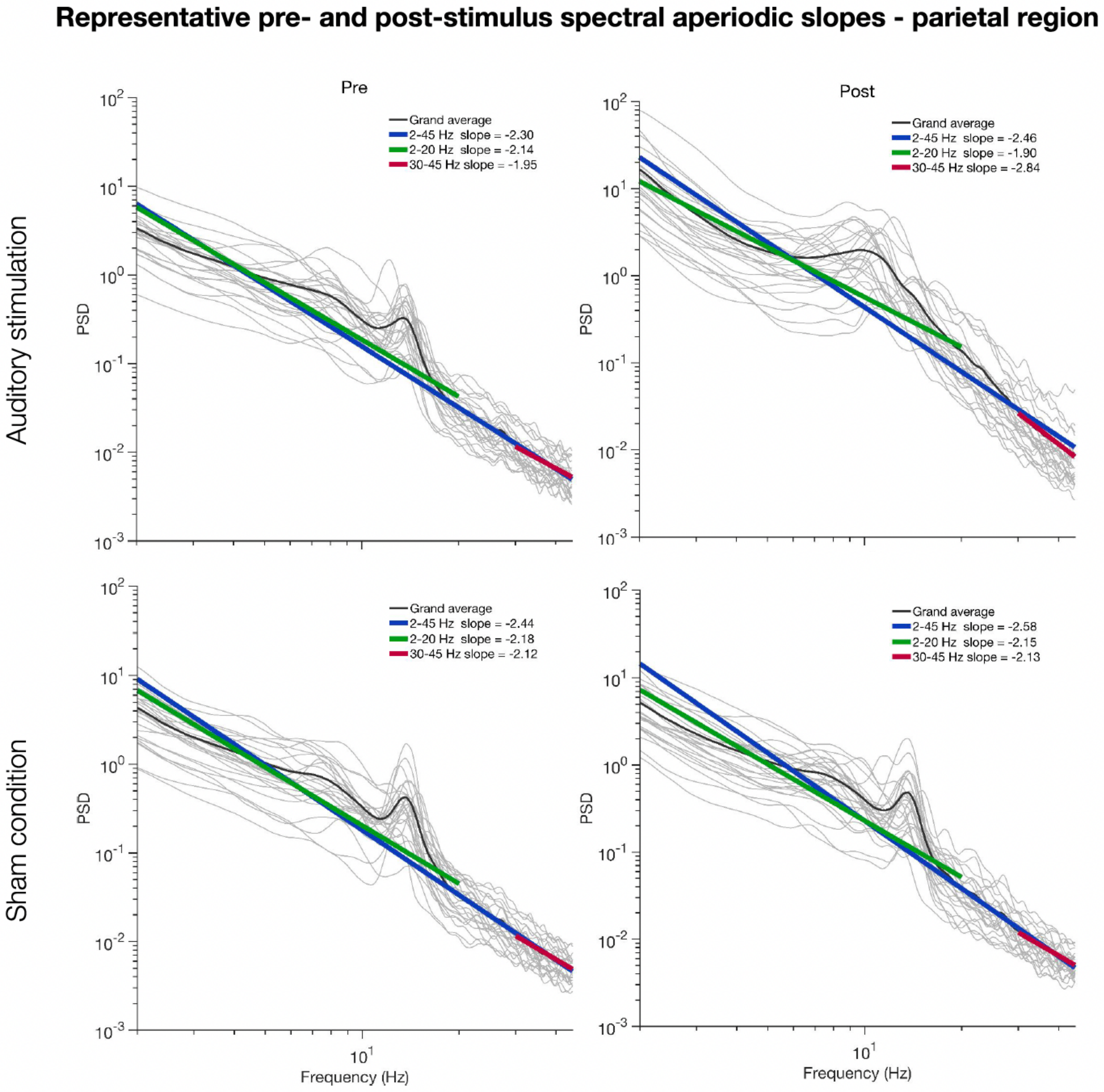



*Figure S3. Representative spectral slope estimates. Representative power spectral density (PSD) profiles before (left) and after (right) stimulation for auditory stimulation trials (top) and sham trials (bottom) in the parietal region of interest. Thin gray lines show electrode-level spectra and thick solid black lines show the grand-average spectrum. Colored lines indicate linear fits used to characterize the aperiodic spectral slope across the full (2–45 Hz; blue), low-frequency (2–20 Hz; green), and high-frequency (30–45 Hz; red) ranges; corresponding slope estimates are reported in each panel.*
